# Cortical crinkles, ripples and wrinkles: The evolution of brain surface texture in bats

**DOI:** 10.64898/2026.12.26.776897

**Authors:** Andrew Orkney, Brandon P. Hedrick

## Abstract

The textural properties of biological surfaces carry important signals of their development, evolutionary history and contemporary function, yet the investigation of these diverse feature-sets is too often treated as subsidiary to the analysis of gross shape. We surmise that this is because tools and approaches to engage these questions have not enjoyed widespread application among comparative evolutionary biologists. We therefore provide an illustrative study, adopting diverse approaches from the biomedical, graphical and language-processing literatures, which empower us to investigate the impressions of brain surfaces imposed on the interior of a representative set of bat species’ skulls. Key findings include the demonstration that cortical folding patterns are more complex in larger species and that bat lineages pursuing distinct foraging ecologies exhibit different folding patterns. We show that independent radiations of paleotropical and American fruit-eating bats have converged upon a similar suite of brain textural properties. We hence affirm that contemporary approaches in manifold mathematics can be used creatively in conjunction with inferential statistics to reveal latent biological insights. In so doing we cultivate new metrics to quantify the complexity of surface textures, identify possible approaches to detect adaptive transitions on phylogenies, and invite the further pursuit and study of these questions.

## Main

Biological shape determines the function of living structures at all scales- from the level of atoms to animals- and is hence a recurrent subject of study across many fields of science- from biochemistry [1, 2] to medicine [3, 4], anthropology and evolutionary biology [5]. Further, many of the shapes studied as benchmarks in the machine object-recognition literature are biological [6]. This broad variety of practitioners have established diverse approaches to quantify shape, including the construction of systems of linear measurements [7], constellations of cartesian coordinates [8], and the parameterization of shape-specific functions [9]. However, while the elaboration of different shape quantification approaches exhibit field-specific histories reflecting the nature of available datasets and scientific ambitions, they converge upon two universal challenges. First, encoding–the representation of highly dimensional shape information in a form that is suitable for study. Second, registration–that is, the alignment of sets of shapes with one another. Registration, in particular, is valuable because two different shapes may map to an identical encoding (they may be non-unique) [10], but these collisions may be disambiguated by leveraging additional information about correspondances between the shapes. For example, the maximum width of two shapes may be similar, but may occur in a different local position on each shape [11].

Let us cultivate an understanding of the general challenges of studying real-world surfaces by first concentrating on the problem of encoding. Let us represent a surface as a polygon; a set of faces that join at vertices distributed in space ***X*** ⊂ ℝ^3^, such that small portions of the surface appear like flat planes from the perspective of any individual vertex. Let us imagine the faces of this polygon approximate realistic properties of a biological subject, including its texture–perhaps the ridges of a fingerprint, the scutes of a tortoise’s shell or so forth. We shall refer to this object as a manifold ℳ. We then imagine the application of a mathematical operation ‘*ϕ*’ centered at the neighborhood of each vertex, such as ‘what is the average distance to neighboring vertices?’. The operator Φ encodes properties of ℳ as a set of numbers: 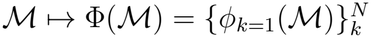, where *k* indexes one of *N* numbers in the encoding (in this case vertices). Intuitively, the distribution of numbers may differ between shapes we wish to compare, and a wise choice of operator may produce distributions that can themselves be parameterized with a smaller set of numbers, providing a means of encoding a shape’s properties in a short format useful to the researcher.

One canny choice of operator is the second derivative upon ℳ–its ‘curvature’–represented by the Laplace-Beltrami operator: 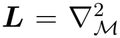. The curvature over ℳ may then be broken-down as a series of eigenvectors and values ***L*Ψ**_*i*_ = *λ*_*i*_ diag(***W*′**1)**Ψ**_*i*_, where ***W*** records the adjacency of neighboring vertices in ℳ, weighted by the respective areas of the polygonal faces they describe [12] and the matrix **Ψ** stores eigenvectors as columns and is defined such that it is Euclidean orthonormal; **Ψ**^′^**Ψ** = ***I***. *λ*_*i*_ is then the eigenvalue associated to the *i*_*th*_ column of **Ψ**, and eigenvalues are sorted such that independent patterns of curvature that explain more variance in ***L***_ℳ_ occur at lower values of *i*. The coordinates ***X*** occupied by ℳ may then be approximated as a convergent series 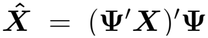–evoking a fundamental similarity to the resonant modes of a musical instrument which sum to form its complete acoustic signature [13]. This provides a straight forward way of reducing the dimension of the encoding: simply truncating the number of columns in **Ψ**, discounting extraneous features–analogous to discarding overtones from a musical recording. Thus, the Laplace-Beltrami operator and the associated spectrum of eigen-values {*λ*} provide a prism that converts a shape into a spectrum of curvatures–a powerful shape descriptor that has been explored in the computer graphics literature for its utility distinguishing different types of shapes, including diverse shapes between which registration is not possible [14].

Beyond the comparison of dissimilar shapes, some scientific fields compare shapes with clear correspondences. For example, in biomedical science, perhaps a collection of 3D images of hearts or brains or so forth are compared by the researcher. We state this relation by denoting the *i*_*th*_ manifold in a set as ℳ_*i*_. Registration then emerges as a constraint that can be leveraged to refine encodings; e.g. for surfaces described in un-aligned bases *v* and *g* separated by a rotation ***R***, registration can be achieved by estimating ***R*** to minimize the cost function 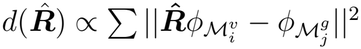 and encodings are thereby simultaneously tuned until they distill a latent set of differences between the studied shapes (e.g. [15]). When there are meaningful correspondences across ℳ_*i*_, basis functions can be shared, and a more efficient encoding can be achieved because only a single set of vectors is required to reconstruct the original shape properties from {*ϕ*}_*i*_. This superior compression is equivalent to learning implicit generalities about the entire set.

This type of operator-based registration can be refined with additional constraints from annotated features or ‘landmarks’ *f* that correspond across surfaces. For example, consider *k* features defined by coordinates 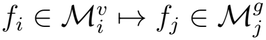 [16]. It can be seen that 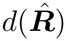 may be refined by elaborating the cost function to minimize displacements of the annotated features across the manifolds we wish to register with one another 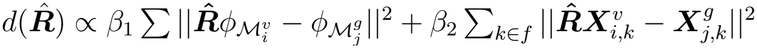, where *β*_1_ + *β*_2_ = 1 is tuned to reflect the relative importance we consider surface curvature and a priori annotations should have upon the alignment. A notable example might be the alignment of two objects with planes of symmetry, such that annotated features are required to disambiguate otherwise equally convincing alignment possibilities.

In other scientific fields, much greater importance is conferred to annotation. Indeed, it is elevated in anthropology [11] and evolutionary biology [17] from a set of constraints to an art-form and the object of study itself. Indeed, the definition of a consistent annotation, known in these fields as a set of ‘homologous’ characteristics, has become so focal that it effectively constitutes part of the compression and may absorb the majority of research effort. Annotations are even permitted to demand the requisite exclusion of other shape descriptors: *“collections of landmarks and the distances among them must be homologous* … *for comparisons to be meaningful,”* [8]–and indeed, it is conventional for the representation of ℳ_*i*_ to be entirely replaced by *f*_*i*_. Implicitly, the imposition of homology as an absolute requirement rather than one among a diversity of constraints restricts the scale of analysis either to specific taxonomic lineages in which the feature-set is conserved, ∀*if* ∈ ℳ_*i*_, or to increasingly sparse annotations that elide much information about the original surfaces; the compression is lossy; ℳ ↦ Φ(ℳ) ↛ ℳ and the nature of the loss is beyond the control of the researcher. This loss necessarily includes all variety where the number of features is inconstant across specimens, which is a property ubiquitous to living things and describes many subjects of scientific interest such as surface texture. The study of textural properties of biological shapes has therefore become somewhat subsidiary to the study of sparse sets of annotations in comparative evolutionary biology even in scenarios where the subject of study is highly textured, such as the surface of mammalian brains (e.g. [18, 19]), where incorporating texture could offer tractable research advantages.

Today, the flowering of machine learning approaches has brought about a period of new exploration among shape scientists in evolutionary biology and a resurgence in the investigation of complete surfaces [20–23]. Yet, much discussion of these developments seeks to contrast them with a traditional standard defined by annotation-only approaches [20, 24, 25]. Further, the discussion of surface methods as ‘landmark-free’ may under-sell the potential benefits of integrating both surface and annotation-based constraints in analysis. We advocate here for the synergistic application of surface and annotation based methods, as in other fields of shape science, to permit the flexible relaxation of hypothesized homology and the holistic encoding of biological surface properties–including their textures.

Here, we make real these aims by investigating the convoluted surface textures of an anatomically and behaviorally diverse [26–30] complement of bat species’ brains, as inferred from the wrinkled impressions found on the interior of their skulls (73 species, 16 families, ≈ 75% of bat familial diversity). Bats are a fascinating group of mammals with clear utility to comparative neuroscience [28, 31], but analyses of gross neuroanatomical variety in bats have been limited to the comparison of the relative sizes of different well-defined functional regions such as the fore and hind brain, hippocampus, olfactory bulb, or total cortical mass etc. (e.g. [32–34]). This may reflect the challenging nature of comparative brain research in bats, because different lineages possess novel surface features whose biological relationships to each other are not known with explicit confidence [35], which further challenges the centrality of annotation-lead shape quantification–and identifies bat brains as an appropriate system to undertake an illustrative study.

To this end, we pursue an inter-related pair of thematic questions. First, we note that the folding of the cortical sheet/outer surface of the mammalian brain is evolutionary labile [36, 37] and is observed generally to become more intense in larger mammals [38, 39], perhaps reflecting constraints imposed by internal connectivity of distant areas of the surface brain [40] or the disproportionate growth of the brain’s outer layers *in-utero* [41]. We therefore examine whether and how this pan-mammalian trend generalizes to the neocotical surface of bats. In so doing, we aim to explore and refine available approaches to represent the intensity and complexity of surface folding, which have historically required full cross sections or surface models of the brain (e.g. [39, 42]), or which do not empower us to distinguish between secular increases in cortical folding and changes in the relative proportion of different brain regions that themselves possess different baseline levels of foldedness.

Second, we pursue the notion that the spatial distribution of cortical folding reflects the hierarchical organization of neuronal tracts/connectivity and therefore information flow and synthesis across the brain [43]. Previous work has suggested relationships between specific folds or folding patterns and cognitive abilities in other mammals (e.g. [44]), but these hypotheses have often been formed *a priori*. Here, we therefore examine not only whether different behaviorally distinct bat lineages (as inferred from a codebook of foraging terms) exhibit distinctive cortical folding patterns, but seek to obtain these insights through an *a posteri* system of discovery that minimizes the imposition of a pre-selected set of hypotheses.

## Methods

### Data

#### Meshes

We collected μ-CT scans from work previously presented in Orkney et al. 2025 [45] and the MorphoSource repository, totaling 73 species across 16 families. We used tools in Avizo 2022.1 to extract the negative spaces within skull cavities, truncating nervous tissue that exited the cranial cavity such as the spinal cord, cranial nerves and paraflocculus [46], and exported the endocranial shapes as water-tight triangular Standford-PLY mesh files. We used the R Morpho and companion Rvcg package to decimated meshes to a target of 20,000 faces with the vcgQEdecim function [47], before applying Rvcg vcgClean and vcgIsolate functions to eliminate non-manifold edges and islands, and re-exported in additional formats including VTK. Finally, we eliminated linear dissection artifacts and random noise by converting meshes to OBJ files with the pyVista Python package [48], computing an eigenfunctional decomposition of the mesh graph Laplacian with the laPy Python library up to 500 eigenfunctions [14,49] and reconstructing smoothed meshes as 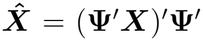, where **Ψ** is a matrix encoding 500 eigenfunctions as column vectors, and ***X*** are the original coordinates.

#### Metadata

We obtained a maximum clade credibility phylogenetic tree representing estimated divergence times between bat species from Shi & Rabosky [50], mapping species that were not represented to close congeners as in Orkney et al., 2025 [45]. We obtained a vector of representative species body masses and a codebook of ecological presence/absence categorizations for bat foraging variety aggregated from the wider literature in Orkney et al. [45]. The bats we study here are a subset of this codebook.

#### Registration

An estimated point-wise correspondence of ‘nearest neighbors’ 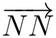 between one discrete manifold to another similar manifold can be found by optimizing the transform which maps local curvature, defined here as the graph-Laplacian ***L***, between the two; 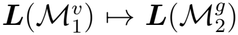 [51]. Solutions to this transform can be found by estimating a matrix ***C*** that aligns eigenfunctions **Ψ** of the discrete Laplacian found on both surfaces; 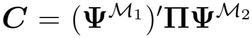, where **Π** is a matrix of vertex-wise correspondences between manifolds ℳ_1_ and ℳ_2_, and **Ψ** are eigenfunctions of their respective graph Laplacians. The problem is constrained by an initial estimate of annotated shared features *f* [51, 52]. *We selected Aethalops alecto*, a brain with few unique features, as a reference template. We then defined *f* dynamically for each species *i* such that ∀*if*_*i*_ ∈ *f*_*Aethalops*_, annotating un-smoothed meshes with a minimum of 4 different estimated features (see Figure 1a–c) in R with the digit.fixed function of geomorph [53–56]. The minimal annotation consisted of the dorsal border between the olfactory bulb and the rest of the forebrain, the rostral most border between the vermis of the cerebellum and the rest of the brain, and the left and right junctions between the lateral aspects of the fore and hindbrain. We added further annotations in instances where estimated surface-surface maps exhibited discontinuiities- usually around the olfactory bulb–a feature which takes diverse shapes across bats. We estimated surface-surface mappings as described with the FunctionalMapping pipeline in pyFM, following their GitHub tutorial [52, 57, 58], applying a preprocessing, fit, and point-to-point estimation step, followed by a refinement with an iterative closest point estimation. In most cases, this produced convincing surface-surface maps, but in the case of *Hipposideros ruber* we applied a refinement using a zoom-out procedure which iteratively increases the dimension of ***C*** [59]. This yielded a sparse vector 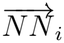 mapping points on each species *i* to *Aethalops*, using a blend of estimated landmarks and the shared patterns of curvature of the manifolds. This was an efficient process–landmarking took a couple of minutes for each specimen and each alignment to *Aethalops* took about 15 seconds on a desktop with 128GB RAM.

**Figure 1:**
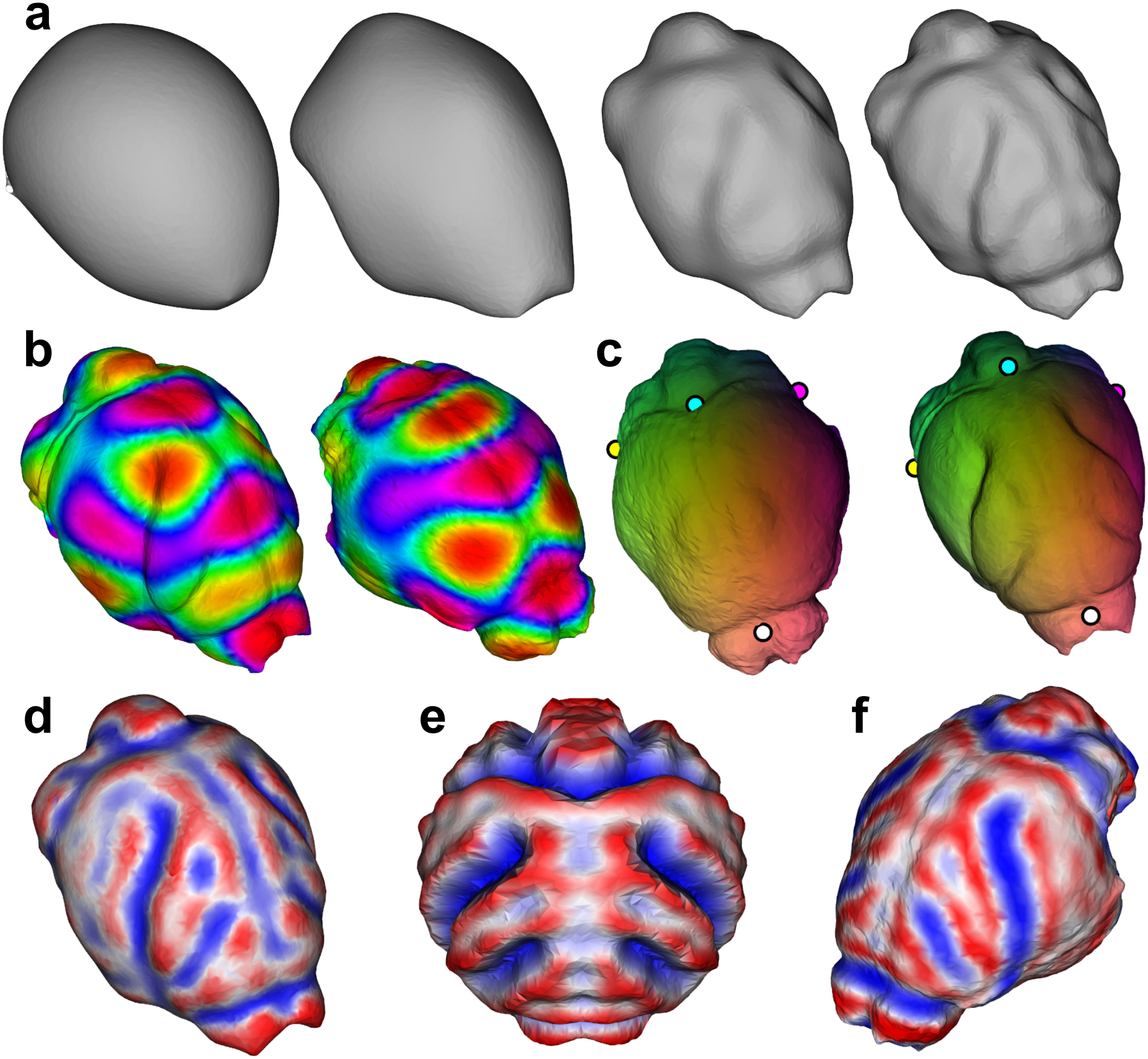
**a** A progression demonstrating the reconstruction of the mesh representing the Vampire *Desmodus rotundus* through 5, 50, 250 and 500 eigenfunctions. The eigenfunctional basis represents a natural spectral decomposition of feautres. **b Ψ**_50_, the fiftieth eigenfunction of the graph Laplacian, visualized on *Desmodus* (left) and *Aethalops alecto* (right). Eigenfunctions are superficially similar, but individual eigenfunctions are not aligned between different meshes. **c** A sparse set of estimated descriptors is defined (points) that is common between the two meshes, informing a linear mapping of eigenfunctions on *Desmodus* to *Aethalops*, following [52, 57, 58]. Resulting estimated correspondences are colored. **d** Surface texture computed on *Desmodus*. **e** An embedding of the surface texture of *Desmodus* in spherical coordinates (*θ,ϕ*) defined by the correspondence coloring to *Aethalops* (**Ψ**_2,3,4_) (view is aboral, rostrum at bottom). **f** A projection of the surface texture of *Desmodus*, reconstructed from a spherical harmonic decomposition in **Ψ**_2,3,4_, onto the mesh representing *Aethalops*. Observe general consistency despite multiple changes of basis.

#### Texture encoding

Having found a consistent set of surface-surface mappings, we then sought to quantify cortical folding from the texture of skull-interior impressions. This requires us to define an operator that recognizes abrupt changes in the sign of curvature (which occurs across folds), but dispenses with gentle aspects of curvature arising from the underlying geometry of the brain–and which is unaffected by sudden spikes.

We first applied a round of Taubin smoothing (*λ* = 1) to all reconstructed endocrania 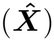 with the Rvcg smooth function to reduce potential spikes. We then defined a ‘fold-squash’ operator that emphasizes fold-like curvatures but flattens extreme spikes, as 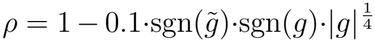, (where 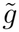 is the median of *g*–the vertex-wise mean Gaussian curvature) clamping the minimum and maximum values to 1 ± 0.2. While we contrived this operator by intuition, we remark that it follows naturally from work in the mathematics literature exploring fractional exponents of the mean Gaussian curvature [60]

We then needed to find a low-dimensional encoding of these curvature maps, and we exploited the surface-surface mapping to *Aethalops* to achieve this. We used the first 3 non-zero eigenfunctions of the Laplacian of *Aethalops* **Ψ**_2,3,4_ to map each vertex to a unique position on the surface of a sphere 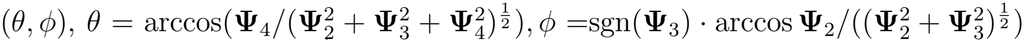. We subsequently used sparse vectors 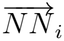 to map a sample of cortical texture from each species to a consistent positional distribution in the *Aethalops* spherical coordinates (Figure 1d-f). Finally, we decomposed cortical textures of each brain in spherical coordinates by applying the spherical harmonic decomposition procedure 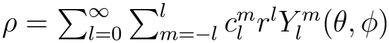, where *Y* are the Legendre polynomials, *l, m* are the whole-number order and degree numbers, *r*^*ℓ*^ is the normalization expression and 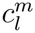 is a set of coefficients which describe the contribution of each function 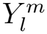 to the overall reconstruction of *ρ*. We used the R cooltools sphericalHarmonics function to evaluate the spherical harmonic functions [61], compiled them as a matrix ***Y*** and estimated 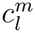 as 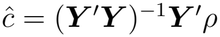. We executed our decomposition up to *l* = 25, producing vectorized embeddings of 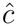 with length 676 (corresponding to 25 harmonics).

## Analysis

### Cortical fold intensity and its relationship to body mass

We reasoned that, should cortical folding increase in bigger bats, the relative power of the spherical harmonic decomposition should be concentrated at smaller angular scales in larger species. We calculated the power spectrum of cortical texture as 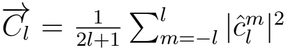, where 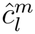 represents relevant entries in 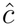. This assessment of power effectively represents the distribution of Dirichlet energy across different angular scales of variation. The histogram of Dirichlet energies is heavily right-skewed, so we took the natural logarithm of 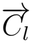–a step analogous to converting a raw sound intensity spectogram to a decibel scale (revealing the utility of earlier conceptually relating our problem to that of music [10, 13]). We then multiplied the power-vector by a mixing-vector ascending from 1 to *n* = 20 so that the dot product of these vectors would produce a scalar that increases as power is redistributed towards smaller angular scales 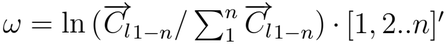. Our truncation at *n* = 20 omits noise that we hypothesize exists at small angular scales.

We graphed *ω* against ln(mass) and observed substantial heteroskedasticity. We hypothesized that this heteroskedasticity might be explained if bats whose brains are specialized to different cognitive tasks exhibit different slopes of *ω* with respect to mass. We leveraged the codebook of Orkney et al., 2025 [45] to divide bats grossly into those that forage for insects, fruit, or both, recognizing that previous researchers have identified foraging-specific cortical allometry in bat brain masses [32]. We then fit generalized least square regressions to explore whether an interaction between these different dietary groups and body mass explains variation in *ω*. We constructed model fits with the R nlme gls function [62] and assessed significance with the R stats anova function. Models were of the form 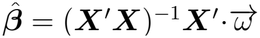, where ***X*** is a design matrix encoding the interaction of dietary groups and body mass, and 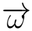 is a vector of *ω* values across species. We compared a constant intercept model (no slope), a global slope model, an interactive model with diet, and an interactive model in which we accommodated a hypothesized autocorrelation structure resulting from shared ancestry among species with the nlme corPagel structure, initiated with an estimate of *λ* = 1.

### Cortical fold complexity

Brains may share similar cortical folding intensities even if they have distinct cortical fold patterns. We are therefore motivated to ask–beyond the gross intensity of cortical folding–whether the complexity of different cortical fold patterns also reflects underlying biological drivers such as body mass; perhaps evoking a greater compartmentalization of the cortex or division of neurosensory streams in larger brains, for example. We approached this question in the context of an encoding problem. Each cortical folding pattern is represented by a vector of parameters 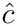 that we arbitrarily set to a length of 676-having observed that this was sufficient to represent even complex brain textures. Perhaps, however, some simpler cortical fold patterns can be reconstructed with a smaller number of parameters. The parameter burden of encodings should therefore proxy the complexity of the encoded object [63].

The effective number of parameters that constitute an encoding can be estimated by their perplexity [64]; *PP* = *e*^*H*^, 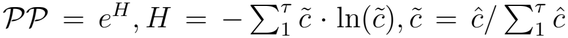, where 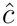 is ordered from largest to smallest. Note, however, the introduction of *τ*, which represents some truncation chosen such that coefficients encoding noise are discounted. Without a truncation, estimated perplexity can be grossly inflated by redundant parameters that are not essential to the encoded signal. A denfensible choice of *τ* is hence essential. To find *τ* we applied the Marchenko-Pastur law for large random rectangular matrices [65], under the presumption that an optimal *τ* should be fairly constant across different brains within our sample and that we could therefore leverage the whole sample at once to constrain its estimation. We bound all ordered vectors 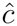 as rows in a matrix to form a 675-rectangular scaled matrix ***A***-omitting the first coefficient which represents the monopolar mode and therefore encodes no texture pattern (we pursue 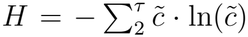). Thereafter, we estimated the rank of ***A*** as 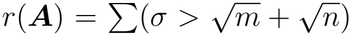, where *σ* are the singular values of ***A*** and *m, n* are its dimensions. We then truncated the projection matrix ***U*** of the singular value decomposition ***A*** = ***U* Σ*V***^′^, to its first *r*(***A***) columns. Independently, we found a matrix factorization of ***A*** = ***QR, Q***^′^***Q*** = ***I***. We then computed the marginal energy of signal-containing subspaces as the series of projections: 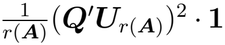 [66]. This empowered us to find *τ* as the earliest instance where the cumulative sum of marginal energies exceeded 0.9, indicating that the subspace captures 90% of variance in signal in ***A***. Thereafter, we graphed *PP* against the natural logarithm of body mass, as before.

### Cortical fold patterns and their association to foraging ecology

Much previous work has emphasized that ecological, taxonomic and anatomical variety in bats accumulated early in their history [50] and is well-described by attraction towards distinct adaptive optima associated with different lifestyles, approximated under an Ornstein-Uhlenbeck dynamic [26, 67]. We therefore followed the lm1ou R implementation of Khabbazian et al. 2016 [68], hypothesizing that the history of changes in cortical texture across bats is described by a ‘shift configuration’ of changes in adaptive optimum across the bat family tree, whose locations are to be estimated. This is a sparse-vector estimation problem solved through a lasso-regression approach. We are interested in the functionally relevant aspects of cortical variety that co-vary with ecological differences between species, and explore adaptation in this object. We discovered this latent portion of foraging-relevant cortical texture as 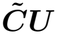, where 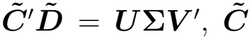 is a scaled and centered matrix of the real components of spherical harmonic coefficients encoding cortical texture, and 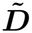 is a scaled and centered matrix of binary diet classifications across 112 bat species, subsequently subset to those present in 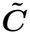. We truncated 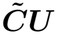 to the first 7 axes, because singular values down **Σ** indicated these explained ≈90% of covariance. We then estimated shifts in adaptive optima across the family tree of Shi & Rabosky [50], optimizing under the phylogenetic Bayesian Information Criterion advocated by Ho et al. [69]. We computed 100 boot-straps to assess confidence in the node-positions of shifts. We visualized and compare estimated brain textural optima by implementing a back-transform 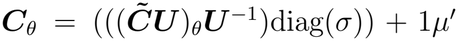, where 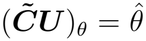 are the estimated model optima, *σ* is a vector of variances of centered columns in ***C*** and *μ* is a vector of column means. We reasoned that the stationary distribution of the Ornstein-Uhlenbeck process integral to Khabbazian et al., 2016’s algorithm is Gaussian [68], allowing us to reduce the discovery of specific brain features that differ significantly between foraging groups to a difference-of-means problem. While Chung et al., 2008 used a multivariate Hotelling’s T^2^ test to distinguish distended regions between objects [15], we are able to simplify further, because 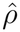 is univariate, reducing the discovery of distinctive cortical folds to a standard difference-of-means statistic problem 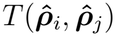, where *i* and *j* represent a basal group and an ecologically novel radiation, to be compared. We employed the Wilcoxon rank test on rank-transformed sets of harmonic-encoded cortical texture 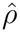 found in both the basal and derived specimens that bracket a supposed transition. As 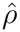 has a large dimension (10^4^), we adjusted for multiple comparisons with the Benjamani-Hochberg correction. We remark that the transitions we can explore with this method are effectively restricted to those in which derived lineages are comprised of several relatively closely related species and it is reasonable to expect that no confounding factor outside of foraging has reshaped brain texture.

## Results

### Registration

Spectral decomposition of endocranial brain impressions affirms that brains can be reconstructed from their discovered eigenfunctions (Figure 1a), and that while eigenfunctions are not consistent across specimens (Figure 1b), an alignment of functions can be estimated with the imposition of an estimated small set of annotated features (Figure 1c), permitting consistent encodings of cortical texture, as evidenced by our capability to transfer texture from one specimen to another (Figure 1d–f).

### Cortical folding intensity

A least squares regression of cortical folding intensity *ω* depending on ln(mass) across species (p_*slope*_= 0.0001, AIC= 730.9, Degrees of Freedom= 72; 71 residual) was substantially preferred to an intercept-only model (AIC= 744.4, Degrees of Freedom= 72; 70 residual) (Likelihood Ratio test= 15.5, p= 0.0001). A regression incorporating an interaction with broad dietary group (insectivore, frugivore or both; p_*global slope*_ *<* 0.0001, p_*diet* * *intercept*_ = 0.18, p_*diet* * *slope*_ = 0.009, AIC= 725.3, Degrees of Freedom= 72; 66 residual) was substantially preferred to the global slope model (Likelihood Ratio Test= 13.6, p= 0.0088). An interactive model incorporating a phylogenetic autocorrelation structure (p_*global slope*_ *<* 0.0001, p_*diet* * *intercept*_ = 0.48, p_*diet* * *slope*_ = 0.004, AIC= 726.0, Degrees of Freedom= 72; 66 residual) was optimized with a refined estimate of Pagel’s *λ* ≈ 0.24, compatible with an ‘early burst’ of rapid evolution establishing large differences between distinct bat families. The slope and intercept coefficients in this model were similar to the ecological interactive model lacking phylogenetic autocorrelation and the autocorrelated model was consequently not preferred (Likelihood Ratio Test= 1.33, p= 0.25).

2*σ* Confidence intervals are illustrated directly in Figure 2a. Visual inspection of estimated confidence intervals around the interactive model show that *ω* broadly increases with body mass (Figure 2a). The slope of this relationship is steepest across insectivorous bats and shallowest in frugivores. Insectivorous bats may exhibit a higher intercept value than bats which are both insectivorous and frugivorous. Frugivores in general have the highest intercept but a wider scatter indicates this is estimated with weak confidence. Visual inspection of the spectrograms of vespertilionid and pteropodid bats, sorted by ascending body mass (Figure 2b), show that the concentration of spectral power is redistributed across higher frequencies as vespertilionid bats increase in size, but that there is no visual change apparent in pteropodids. Visualized examples of *ρ* on original brain surfaces, and 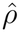 reconstructed in a spherical harmonic eigenfunctional basis, are provided in Figure 2c.

**Figure 2:**
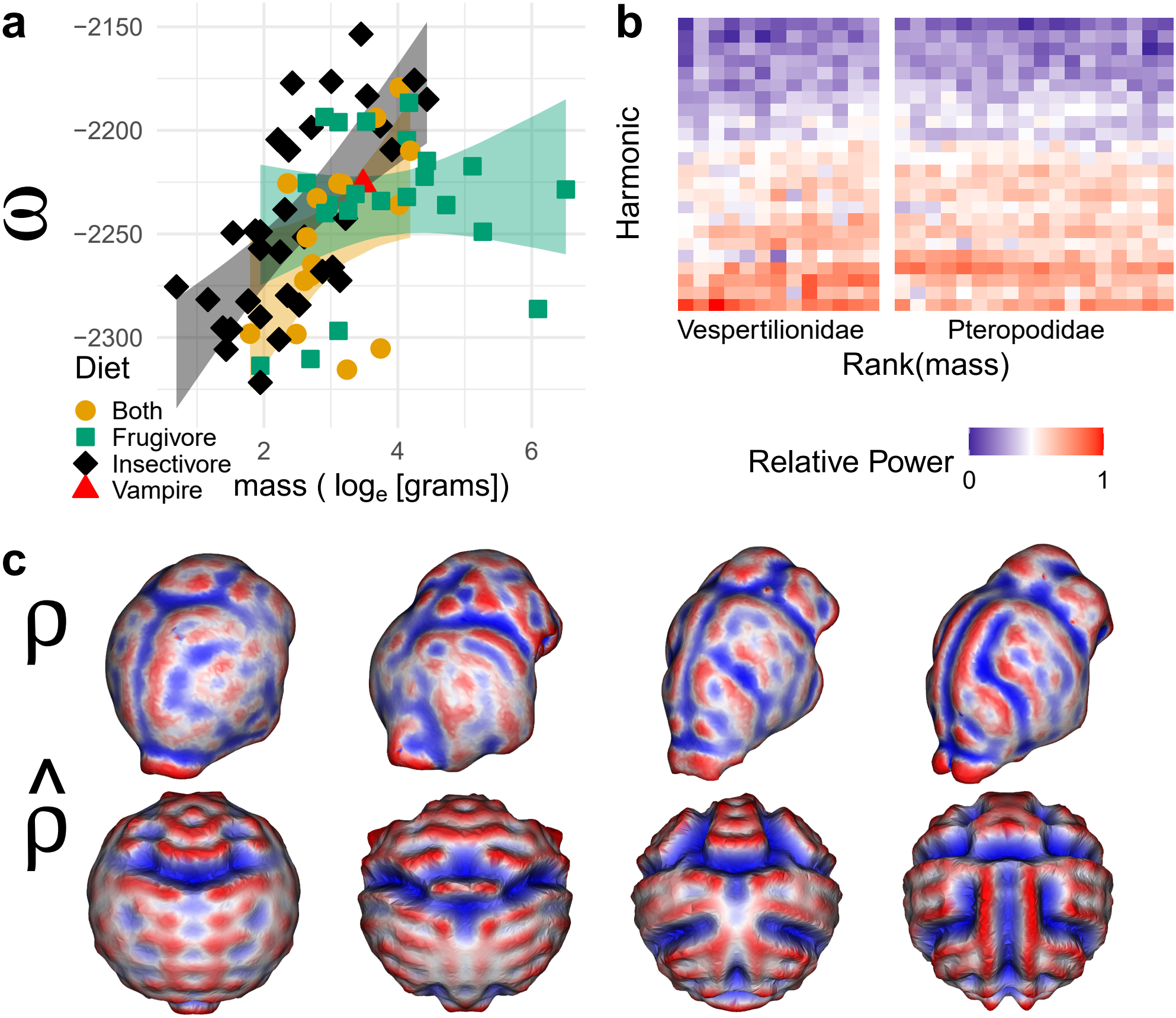
**a** The intensity of cortical folding *ω* tends to increase with body size across bats (*n* = 73). This increase is more pronounced in insectivorous bats. **b** The power-spectra of spherical harmonic coefficients describing cortical texture are presented for the families Vespertilionidae (Insectivorous, *n* = 13) and Pteropodidae (Frugivorous, *n* = 18). Each column represents 1 species, and species are ordered by mass within their respective families. Spectral power is redistributed towards higher harmonics in larger vespertilionids, but no change is evident within Pteropodidae. Sampled vespertilionids range between 4 and 35 grams (*>* 2 ln orders), pteropodids from 18 to *>*600 grams (*>* 3.5 ln orders). Commensurate *ω* ranges are −2296 to −2154 and −2286 to −2187. **c** *ρ*: The original cortical textures of 4 representative specimens, increasing in *ω* from left to right: *Thyroptera tricolor, Craseonycteris thonglongyai, Platyrrhinus helleri, Mimon cozumelae* (rostrum at bottom, aboral surface faces left). Masses: *e*^1.44^, *e*^0.69^, *e*^2.64^, *e*^3.68^ ≈(4, 2, 14, 40 grams) 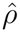: Cortical texture reconstructed with spherical harmonics in a shape-independent coordinate system (aboral view). *ω* values are −2306, −2276, −2252 and −2194.

### Cortical folding complexity

Our definition of cortical fold complexity, *PP*_*τ*_, is optimized with a truncation performed at *τ* = 64 top spherical harmonic coefficients, where the ordering of coefficients is allowed to vary arbitrarily across different species (Figure 3a). This truncation decision captures 90% of the marginal energy of the block of spherical harmonic encodings, and coincides with the truncation decision where the adjusted goodness of fit between fold complexity and body mass is maximized. The relationship between fold complexity and body mass is depicted in Figure 3b, where it is evident that brain folding becomes increasingly complex in larger bats and that this pattern transcends foraging guild, with the exception of 3 outliers (*Pteropus alecto, P. scapulatus* and *P. pumilus*)–all austro-indomalayan bats and the full quota of *Pteropus* in our dataset. While the diet of *pumilus* is known poorly, the others have a penchant for nectars and pollens. We therefore estimated a reduced fit. Removing the top 4 absolute residuals from the initial fit captures all 3 conspicuous foxes–affirming that these bats were the primary exceptions. The insectivorous Molossid *Eumops auripendulus*, is the remaining omission. The new estimated trend possesses a pseudo-R^2^ of ≈ 0.33 (Degrees of Freedom= 67, *p*_*slope*_ ≈ 0, *p*_*intercept*_ ≈ 0). Partial stacked spectrograms are displayed in Figure 3c-d, to evoke an understanding that the perplexity (‘evenness’ of the distribution of coefficients encoding cortical folding) changes across bats with increasing body mass. The lowest coefficients become less important, while the highest coefficients become more important–representing an increasing parameter burden necessary to describe cortical folding in larger brains. The 3 columns on the right of each subplot correspond to exceptional flying foxes that did not conform to this general trend.

**Figure 3:**
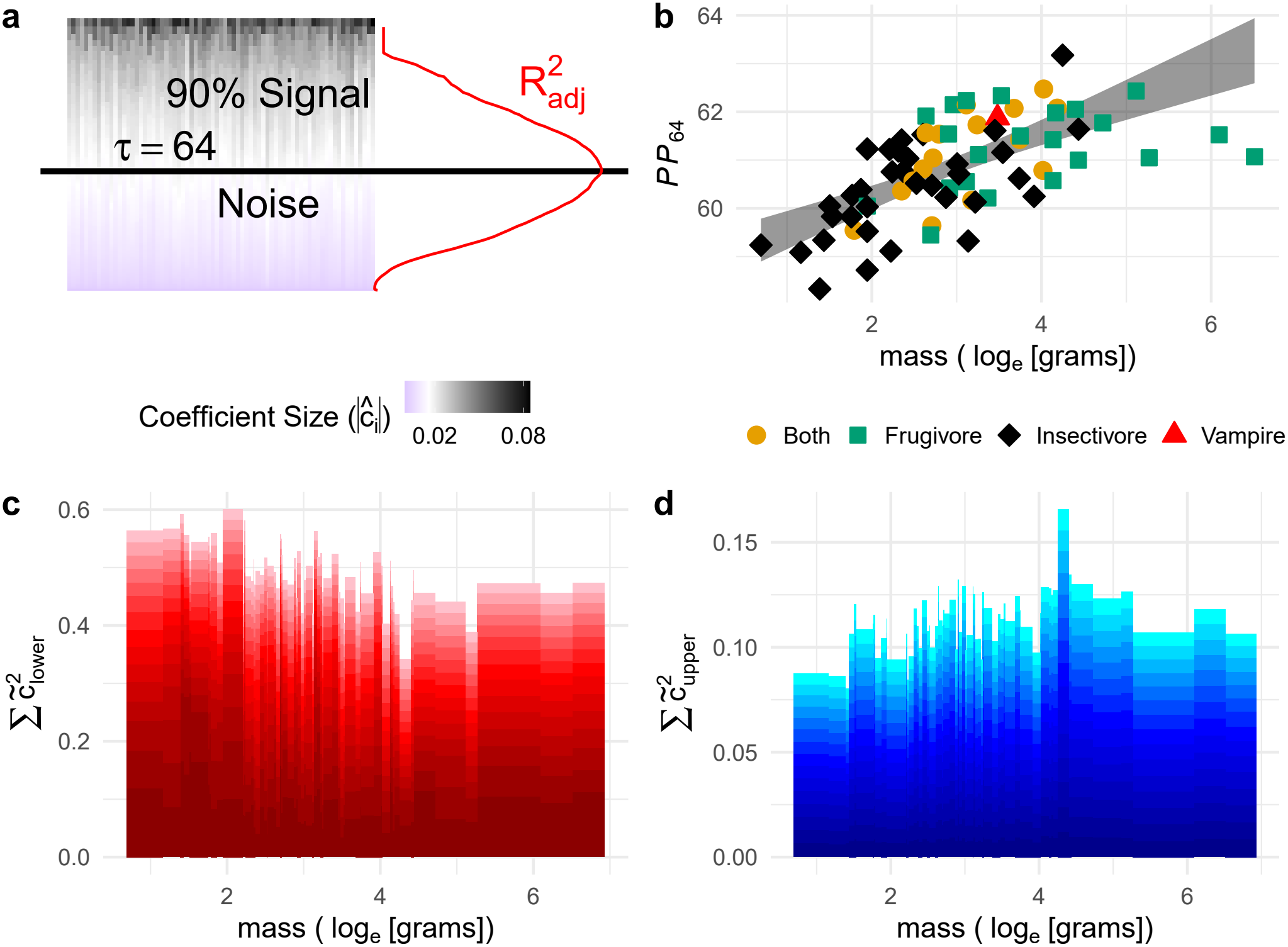
**a** Rain-gram of ordered spectral coefficients, descending in value from top to bottom, 1 column per species. Color scheme diverges at the 90^th^ quantile. A truncation at *τ* = 64 coefficients coincides with this quantile, capturing 90% of the marginal energies of the encoding coefficient matrix. Further, 64 aligns with the truncation value at which the relationship between *PP* and body mass is maximized. **b** A plot of cortical fold perplexity (*PP*), truncated at *τ* = 64 top coefficients, reveals a positive relationship to body mass that transcends family and foraging divisions across bats. The three outliers on the far right are all large flying foxes. **c** Spectrogram of the square of the lower 15 normalized coefficients (truncated at *τ* = 64) generally declines with body mass, while the reverse **(d)** is true for the top 15 coefficients. The 3 flying foxes represent exceptions to this trend.

### Cortical folding style

Our lasso regression estimate of shifts in optimal brain textures associated with interspecific differences in foraging habits produces a likeliest estimate of 14 shifts across crown bat evolution (see Figure 4). Support across 100 bootstraps is high; only 2 are below 70% and 9 are above 90%). Strongly supported shifts are attested at the roots of the two major fruit-eating radiations of bats, the Phyllostomidae and Pteropodidae. Insectivorous bats, by contrast, tend to share a similar suite of brain textural features that transcends their distribution across different families. A variety of shifts leading to single distinctive species are scattered throughout the wider tree. Within the Pteropodidae potential species-specific shifts in brain texture are associated with obligate nectarivory in species such as *Notopterus* and *Nanonycteris*. A shift towards an independent cortical folding style in *Pteropus* is not well supported (54% of bootstraps), but may be confounded by poor knowledge of the diet of *P. scapulatus* and would perhaps be supported had we sampled a greater number of flying foxes. We opine that our dataset does not include continental Asian or insular African flying foxes. By contrast, all shifts outside of Pteropodidae are associated with the acquisition of specialized vertivory, such as taking lizards, fish or blood. Visualizations of back-transformed optimal modeled brain textures 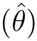 and the real brain textures of corresponding species (*μ*) are portrayed for comparison.

**Figure 4:**
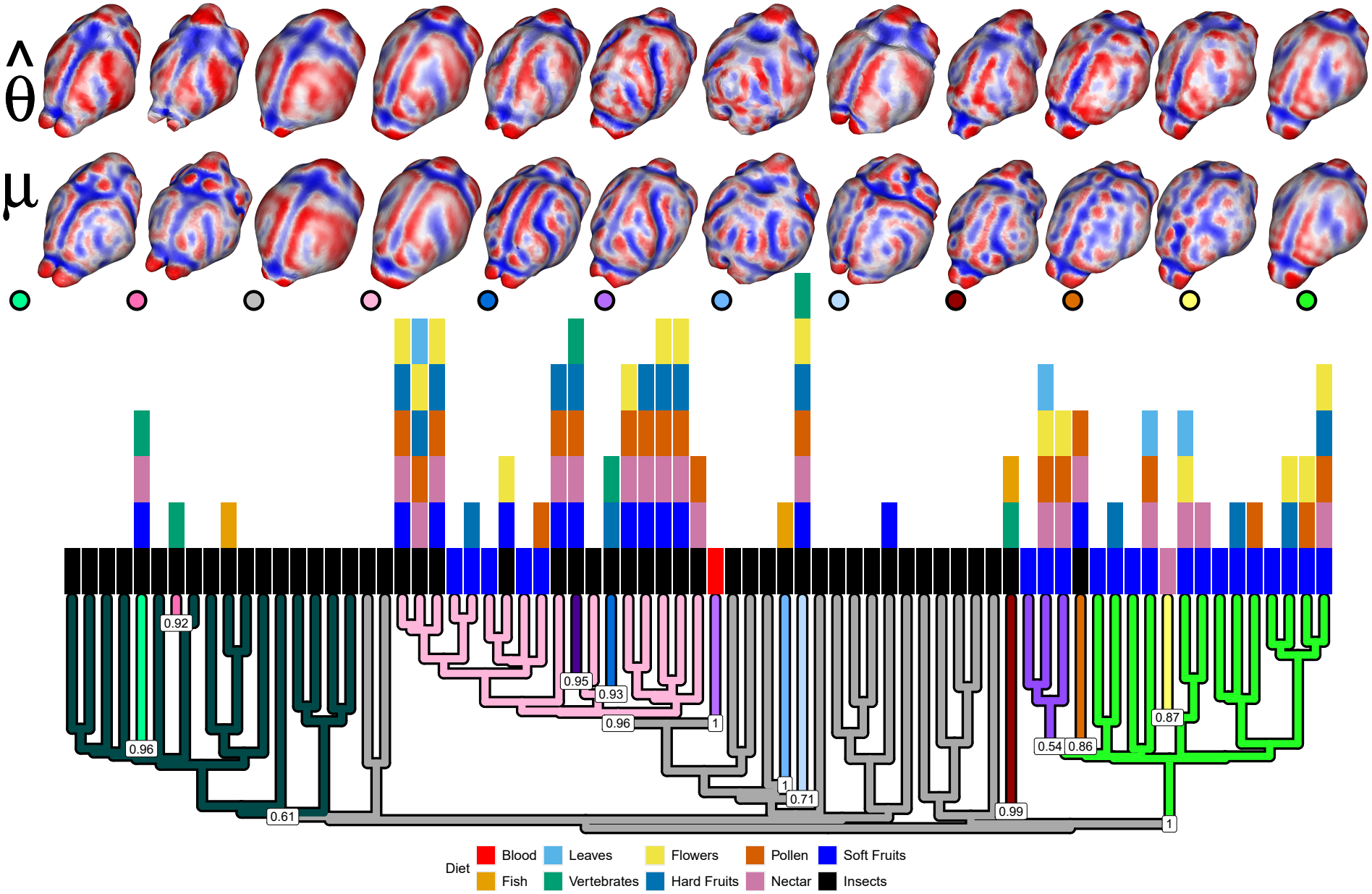
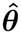: Brain textural optima estimated under an Ornstein-Uhlenbeck dynamic, projected on representative brain shapes. Colored spots correspond to sub trees. Only optima with bootstrap support *>* 0.7 represented as spots, and the optimum associated with *Mimon crenulatum* is neglected, because *Mimon cozumelae* is similar. Major shifts occur at the origin of Pteropodidae and Phyllostomidae, with subsequent internal shifts inside each group. ***μ***: Observed brain texture within each sub tree; textures are the mean of spherical harmonic embeddings 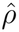 when a sub tree has multiple species, and the original curvature *ρ* is presented when sub trees contain only 1 species. **Bar chart**: Dietary items taken by different species. **Phylogeny**: all shifts (*n* = 14) colored, with bootstrap supports annotated. *μ* identities from left to right: 1 *Antrozous pallidus*; 2 *Scotophilus leucogaster*; 3 Polyphyletic assemblage of insectivores including Vespertilionidae, Molossidae, Natalidae, Mormoopidae, Myzopodidae, Emballonuridae, *Thyroptera*, and the Rhinolophoidea; 4 Phyllostomidae; 5 *Mimon cozumelae*; 6 *Desmodus rotundus*; 7 *Noctilio leporinus*; 8 *Mystacina tuberculata*; 9 *Megaderma lyra*; 10 *Notopteris macdonaldi*; 11 *Nanonycteris veldkampii*; 12 Pteropodidae.

The mean brain textures of large groups, such as insectivores, Phyllostomidae and Pteropodidae, are accurately reconstructed by model optima. Insectivorous 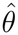 possesses deep transverse and longitudinal fissures and exposed midbrain structures such as the inferior and rostral colliculi (see Figure 5a-c). A sulcus with parasagittal orientation is evident on the telencephalon, potentially evoking the rostrally positioned sylvian sulcus or the ‘unknown’ sulcal feature identified in rhinolophoid bats [35]. The structure of insectivorous 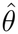 appears otherwise lissencephalic. This does not mean that insectivores universally lack more elaborate cortical folds–only that a modeled brain with relatively few sulci represents a likely description of the group as a whole and that individuals do not tend to deviate from this baseline sufficiently to motivate the identification of further shifts by the lasso regression. Manual inspection of individual insectivores reveals variety; some species such as *Pteronotus davyii* possess a deeply incised sylvian sulcus that extends to almost become confluent with the transverse fissure, and there is a clear orbital sulcus dorsal to the olfactory bulb (Figure 5d). In *Pippistrellus subflavus*, by contrast, the sylvian sulcus is shallow, rostrally positioned and is only evident at the lateral most telencephalon (Figure 5e). We remark that the brain of *Pteropus scapulatus* appears to suffer from an aliased encoding (Figure 5f) which frustrates the longitudinal striped pattern evident on the original telencephalic brain surface.

**Figure 5:**
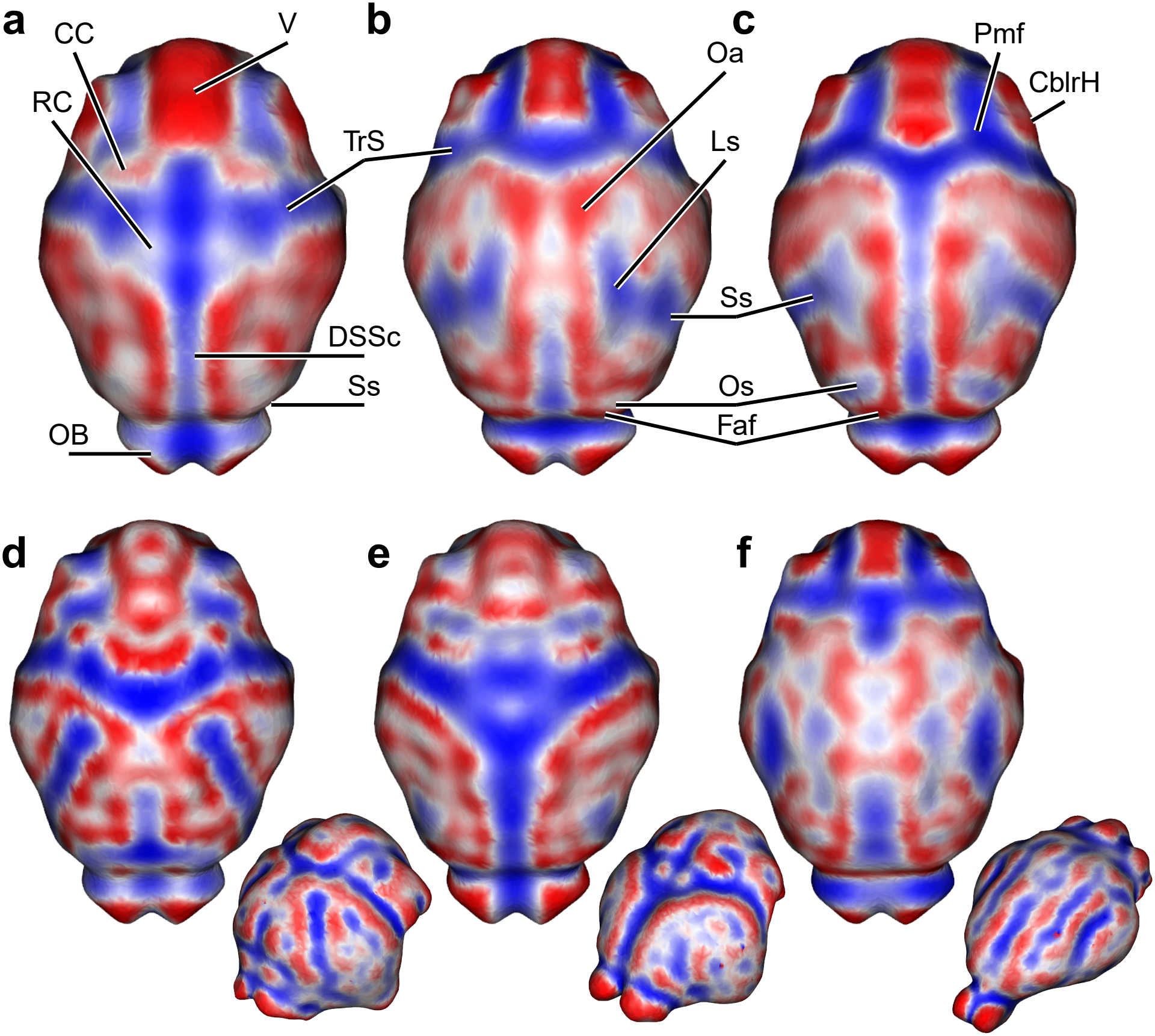
**a** Visualization of insectivore 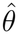 projected on *Aethalops*. **b** Visualization of Pteropodidae 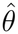 projected on *Aethalops*. **c** Visualization of Phyllostomidae 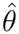 projected on *Aethalops*. **d** Projection of *Pteronotus davyi* 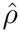 on *Aethalops* accompanied by original *Pteronotus* brain shape and texture *ρ*. **e** Projection of *Pipistrellus subflavus* 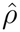 on *Aethalops* accompanied by original *Pipistrellus* brain shape and texture *ρ*. **f** Projection of *Pteropus scapulatus* 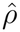 on *Aethalops* accompanied by original *Pteropus* brain shape and texture *ρ*. Acronyms as in [46]; CblrH: Cerebral Hemisphere; Faf: Frontal Area Field; Cc: Inferior/Caudal Collucili; DSSc: Dorsal sagittal sinus cast/Longitudinal Fissure; Ls: Lateral Sulcus; Os: Orbital Sulcus; Oa: Occipital area; OB: Olfactory Bulb; Pmf: Paramedian Fissure; RC: Superior/Rostral Colliculi; Ss: Sylvian Sulcus; V: Vermis.

The pteropodid 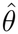 exhibits a prominent longitudinal fissure, and a ‘lightning-bolt’ shaped depression on the dorsal telencephalon. The lateral part of this feature corresponds to the sylvian sulcus, but its caudo-medial component may represent the lateral sulcus, and the connection between the two may correspond to the ‘bridging sulci’ identified in Maugoust et al., 2023 [46]. We note that the projected positions of the sylvian sulcus on the template brain differ considerably between insectivores and pteropodids. A small telencephalic sulcus superior to the olfactory bulb, with transverse direction, is evident in pteropodids, corresponding to the orbital sulcus identified by Maugoust et al., 2023. Beside these observations, we note that the visual processing areas of the dorsal occipital lobe are prominent and that the caudal telencephalon overlaps the midbrain entirely such that the colliculi are totally obscured.

The estimated phyllostomid 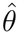 is similar to the pteropodid 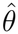. The telencephalon overlaps the midbrain, a sylvian and orbital sulcus are both evident with similar positions and orientations to the Pteropodidae. The sylvian sulcus becomes diffuse towards its medial termination and does not exhibit a ‘lightning bolt’ organization, consistent with the absence of further medial folds such as the lateral and bridging sulci. The orbital sulcus is more pronounced than is evident in the Pteropodidae, such that the area immediately rostral of it forms a distinct bilateral prominence immediately dorsal to the olfactory bulb. This area corresponds to the frontal auditory field [70].

Vertivorous bats outside of the Pteropodidae appear to exhibit a syndrome of similar features; *Antrozous pallidus, Scotophillus leucogaster, Mimon cozumelae, Desmodus rotundus* and *Megaderma lyra* all possess a prominent frontal auditory field and a sinuous sylvian sulcus. In the case of *Desmodus, Megaderma* and *Mimon* this sulcus is deeply recessed and its caudomedial end continuous parallel to the longitudinal fissure. *Mystacina tuberculata* is also predicted to possess a prominent sylvian sulcus, but its actual telencephalic structure might better be described as lissencephalic. The mediodorsal occipital lobe of *Desmodus* is prominent-resembling the condition in pteropodids, but this feature is generally neither predicted or present among other vertivores. Several vertivores possess prominent inferior colliculi (e.g. *Scotophillus, Antrozous, Noctilio, Mystacina, Megaderma*). However, this feature is only convincingly predicted by the model optimum of *Antrozous*, with present but weak predictions in *Noctilio, Mystacina* and *Megaderma*. The feature is absent entirely in the predicted brain texture of *Scotophillus*. We remark that the insectivorous phyllostomid *Lophostoma evotis* was not identified by the lasso regression, even though manual inspection revealed its exhibition of an exceptionally small but none the less visible pair of inferior colluli in the transverse fissure–an otherwise unusual trait among phyllostomids.

We tested explicitly whether cortical folding patterns differ between a polyphyletic insectivorous assemblage and the Pteropodidae, the insectivorous assemblage and the species belonging to the Phyllostomidae optimum, and explored whether derivative lineages within Pteropodidae demonstrate a consorted difference to the rest of the family (Figure 6). The self-similarity matrix of cortical latents in Figure 6a demonstrates that leading self-similar structure distinguishes the cortical latents of Pteropodidae from all other bats. Detailed review of Figure 6a demonstrates that the transition from an insectivorous ancestor (pooling the Vespertilionidae into this group) into a pteropodid-like brain is associated with the infolding of the sylvanian sulcus, which joins sinuously towards the dorsal aspect of the telencephalon with a parallel lateral sulcus. Additional cortical changes include the eversion of transverse fissure, which is recessed in insectivores, but is on-lapped by the expanded telencephalon and occipital lobe in Pteropodidae. The eversion of the bifid olfactory bulbs is also evident and we attribute this to an expansion of this tissue. We subtracted the first eigenvector of the self-similarity matrix and revealed a residual checkerboard pattern of self-similarity, which emphasizes a mutually exclusive self-similar structure between predominantly insectivorous and predominantly frugivorous radiations of bats (6b). Indeed, we note that the cortical changes required to transition from an insectivore-type brain to a phyllostomid frugivore are similar to those observed in Pteropodidae. A prominently incised sylvanian sulcus is apparent, although its dorsal termination is simpler, along with eversion of the olfactory bulbs and caudal expansion of the occipital area. We zoom in to review specifically the portion of the self-similarity matrix associated with Pteropodidae (6c) and observe that the bulk of putative divergent lineages are aggregated into a single self-similar cohort that exhibit Pteropus-like features. These bats differ from the rest of the Pteropodidae only in the modification of the curvature of the olfactory bulb, which we observe is often anteriorly projected with a more cylindrical profile in these flower-foraging species (see Figure 5f; *Pteropus scapulatus*).

**Figure 6:**
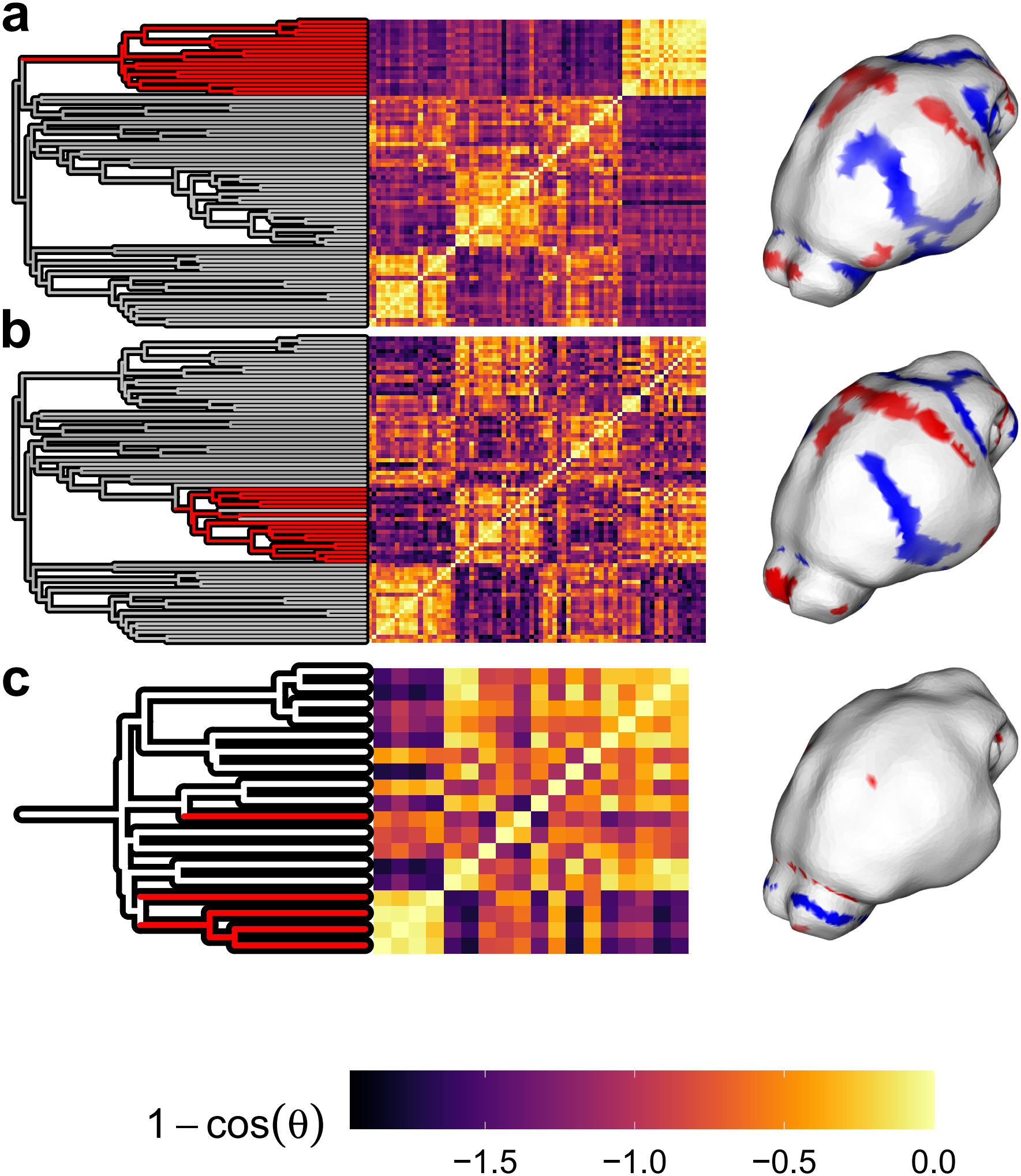
**Left:** Phylogenetic tree highlighting **a** Pteropodidae **b** Phyllostomid bats, omitting those with *>* 95% boot-strap support for membership to a distinct cortical optimum. **c** All lineages within Pteropodidae that have putative (boot-strap support *<* 95%) membership to distinct cortical optima. **Center:** Self-similarity matrices (1-cosine-theta distance) of the foraging-relevant cortical latents 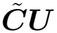. **Right:** Wilcoxon test results on rank-texture between derived cortical optima and their proximal ancestors. (insectivores → Pteropodidae; insectivores → Phyllostomidae; Pteropodidae → derived pteropodid lineages (aggregated as a single collective)). **Red:** More convex **Blue:** More concave. Only values *P*_*adj*_ *<* 0.05 shown.

## Discussion

Here, we identify major evolutionary trends and adaptive differences in cortical texture across bats even though alignments of brain geometry to the template *Aethalops* brain necessarily needed to accommodate uncertainty and our initial set of annotated features were both deliberately sparse and estimated (Figure 5). This is a key achievement, because this type of feature uncertainty and sparsity problem is general in evolutionary morphology. Our further achievements include the organized definition of metrics to proxy both the intensity and the complexity of cortical folding–as inferred from endocranial surface texture. We also observe that optima identified by the lasso-regression search we undertook following [68] are highly redundant with structural patterns along different eigenvectors of the self-similarity matrix of cortical latents among species (Figure 6). This evokes the possibility that the search for changes in adaptive zones across trees can be viewed as a matrix factorization problem, and that this perspective may indicate an alternative way of estimating transitions to different adaptive zones across trees.

We believe that our definition of textural complexity, drawing inspiration from the application of the Shannon entropy in the Natural Language Processing and biodiversity literatures [71], extends upon other contemporary surrogates for complexity. These include measuring the reconstruction error imposed by truncating a spherical harmonic encoding at some pre-defined term [72], the slope of additional surface area added to the reconstruction by additional spherical harmonic functions [73], and the direct calculation of the surface area of the brain relative to a sphere of the same volume [74]. In the latter case the authors appraised shape rather than texture, but an analogy between the two can be seen. We believe that the latter case represents a simplification of the slope-test (with the two most extreme data points–a sphere and the full surface–informing the slope). We conjecture that relative surface area approaches can be shown to be special cases of the Shannon entropy of the encoding granted certain assumptions are met. By intuition, we contend that the strongest assumption is that the distribution of surface texture can be approximated by the distribution of continuous random noise–such that the increases in the area of the reconstruction decay smoothly with increasing resolution. We suggest that this special condition is violated in animal brains with comparatively simpler folding patterns.

We also remark that our definition of cortical fold intensity *ω* can be derived as a special case of the surrogate for cortical fold complexity PP under special conditions, by including the monopolar mode: 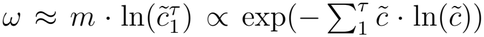. We hypothesize that these conditions include a definition of the vector *m* that is monotonically increasing and that the magnitude of spherical harmonic coefficients that encode brain texture is approximately ordered in a decreasing fashion with harmonic *l*-number. We believe this latter condition is satisfied when the distribution of texture can be approximated by a function such as Perlin noise or various Turing-patterns (e.g. [75, 76]).

Beyond a body size scaling relationship to cortical folding, we have shown accumulation of cortical textural diversity across bats is consistent with an early-burst of rapid evolution near the origin of the wider group, and is well-sorted with respect to foraging ecology. We comment that this is potentially consistent with the dynamics of an adaptive radiation. Direct visualization of estimated textural optima in different parts of bat phylogeny motivate intuitive hypotheses, such as the association of prominent surficial exposure of the inferior colliculi (auditory processing nuclei of the midbrain) with the pursuit of insects by echolocating bats–or the elaborated frontal auditory field of the Vampire bat. We observe that previous experiments have demonstrated Vampires can distinguish the breathing signatures of different individual humans [27], owing to their robust spectral sensitivity to the frequency window bracketing mammalian breathing.

We comment with interest on recent work showing that the emergence of cortical folding *in-utero* can be simulated from the disproportionate growth of the cortical sheet, initialized from the unfolded fetal brain manifold, and estimated by tuning a parameterization of growth mechanics [41]. We remark that the bats across our dataset have hugely variable brain shapes (e.g. the flattened discoid brain of *Tylonycteris pachypus* or the domed brain of *Centurio senex*, often reflecting their specialized cranial functions (*Tylonycteris* must pass its head through slits in its bamboo-hollow nest, while *Centurio* must accommodate massive temporalis muscles along its skull to have the power to crunch hard fruits). However, these bats with characteristic head shapes do not have unusual cortical folding patterns in comparison to their close relatives that have less specialized head-shapes. This potentially invites the possibility that the emergence of cortical folds *in-utero* represent a developmental constraint. We suggest that cortical folds in bats with specialized head-shapes must form prior to the subsequent distortion of the skull, so that the adaptation of cranial shape does not distort folding patterns integral to cognitive function–and encourage the pursuit of this question in fetal bat specimens, which are abundant in museum collections. Noting that different bat lineages exhibit greater cortical folding with increased size, and that independent frugivore lineages possessing expanded telencephala exhibit convergent emergence of sylvanian folds, we wonder, with reference to Yin et al. 2025 [41], whether this reflects a consequence of grey matter expansion within the brain, rather than tractographic re-organization. Full 3D brains are required to investigate this question–a data resource not available to us here.

We recognize the capacity for significant future improvement in our approaches–not least that the surface of the brain captures only a subset of its gross folding pattern. In particular, we remark that the spherical harmonic embedding of cortical texture within bats of the *Pteropus* genus, *Notopterus* and *Nanonycteris* typically fails to capture subtle parasagittal folds such as the lateral sulcus (see *μ* row in Figure 4 and Figure 5f), although the lateral displacement and parasagital orientation of the sylvian sulcus is described and accurately captured by estimated ecological optima. Some highly folded brains within Pteropodidae therefore appear to possess almost smooth/lissencephalic telencephalic textures when they are reconstructed from harmonic embeddings. We regard this as an optimization problem emerging either from their initial alignment to the template brain, or our choice of vertex-wise texture operator. We therefore surmise that the folding intensity and complexity in the *Pteropus* bats in our dataset is underestimated. We also recognize potential confounding when different brain regions on-lap one another in different species. We therefore identify partial shape matching [77–79] as an avenue for further exploration to better accommodate the evolution of biological surfaces with occlusions. We further consider the limitation that the perception of cortical folding patterns we have explored here is necessarily limited not only just to those patterns evident at the brain surface, but specifically to those which leave an impression on the interior of the skull (although generally fine sulcal texture is observed in endocranial impressions of small to medium sized mammals in spite of the effects of overlying blood vessels, dural membranes and sinuses [80]).

We hope that our investigation here serves as a demonstrative exploration to motivate further organized attempts to investigate manifold properties of animal tissues among comparative evolutionary biologists–including biological textures–and to take steps to explore a greater mathematical zoo of approaches beyond conventional morphometrics and phylogenetic comparative methods. We comment with excitement that many comparative animal biologists and practitioners of geometric morphometrics already possess a wealth of full-surface meshes and annotated feature-sets, positioning them to extend and deepen previous works (or indeed, when these data are publicly available, providing opportunities to independent researchers). Rather than the isolated application of methods developed in different scientific areas, we encourage the fruitful combination of methodologies from disparate fields including the music and language literature. We reflect that it may be necessary to relax well-established criteria for shape analysis in comparative biology, such as the explicit a priori formation of hypothesized homologies across specimens. Indeed, as the field transitions into the age of machine intelligence, we anticipate that the traditional manual role of the researcher in this process will at first diminish (e.g. [81]) and that perhaps eventually the imposition of a human-defined annotations will be regarded as a potential source of researcher-imposed bias.

## Data Availability

Estimated spherical harmonic coefficients representing brain texture will be provided in a Git Repository and Zenodo deposition, along with supporting metadata necessary to reproduce our analyses: https://github.com/aorkney

## Code Availability

Simplified R and Python codes demonstrating our data embedding pipeline and analyses will be made available in a dedicated Git Repository and Zenodo deposition under https://github.com/aorkney.

## Acknowledgments

We acknowledge The University of Michigan Museum of Zoology (UMMZ) for access to specimens indexed on MorphoSource. Permission was granted by Professor Cody Thompson. We acknowledge the American Museum of Natural History (AMNH), Cornell University Museum of Vertebrates (CUMV), Harvard Museum of Comparative Zoology (MCZ), Yale Peabody Museum (YPM), Smithsonian National Museum of Natural History (USNM), Museum of Vertebrate Zoology University of California Berkeley (MVZ), and the Muséum National d’Histoire Naturelle Paris France (MNHN) for use of bat μCT scan data generated from specimens housed in their collections.

We acknowledge MorphoSource for curation and hosting of these data. We acknowledge the American Museum of Natural History, Cornell Institute of Biotechnology and Harvard University Center for Nanoscale Systems (CNS), for use of their biological imaging facilities. μCT data were collected in part at the Cornell Biotechnology Resource Center, Cornell Institute of Biotechnology with Doctor Teresa Porri. This work was performed in part at the Harvard University Center for Nanoscale Systems (CNS); a member of the National Nanotechnology Coordinated Infrastructure Network (NNCI), which is supported by the National Science Foundation under NSF award no. ECCS-2025158. We acknowledge William Coulter Hooker for discussing mixing-vectors, which resulted in the realization that the spectrogram should be log-transformed, that values in the mixing vector should ascend and should be truncated at some order to omit noise. This insight motivated lead author AO to connect narrative concepts of the manuscript to the Natural Language Processing literature. We acknowledge Professor Erin Hecht for her valuable support and encouragement. We acknowledge Professor Duncan Irschick for his collegiate support, and for reading and evaluating the manuscript draft.

## Author Contribution

A.O. Conceived the study, collected initial scan data, produced surface meshes, executed analyses, produced visualizations and wrote the manuscript. B.P.H. collected initial scan data, read and reviewed the manuscript.

## Ethics declaration

This work did not require ethical approval from a human subject or animal welfare committee.

## A.I. use declaration

A.O. was aided by suggestions from Gemini 3 in Google Search results in the production of this manuscript. These were used to identify color palettes accessible to a broad number of individuals with different color vision deficiencies, and to draft expressions for normalization factors for spherical harmonic functions and find L^A^TEX symbols for mathematical expressions. Further, mathematical expressions were submitted to Gemini 3 to check that no mistakes could be identified. Gemini 3 was also used to formulate the linear algebraic implementation for cumulative marginal energy sums in R.

